# Restoration of KIF1C expression enhances cardiac regeneration and function in the non-regenerative heart by promoting YAP activation

**DOI:** 10.64898/2026.12.14.774055

**Authors:** Babita Yadav, Shakti Prakash, Venkatesh Boya, Ambalika Gond, Himalaya Singh, Arti Guleria, Shashi Kumar Gupta, Kumaravelu Jagavelu

**Affiliations:** Pharmacology Division, CSIR-Central Drug Research Institute, Lucknow, 226031, U.P., India; Academy of Scientific and Innovative Research (AcSIR), Ghaziabad-201002, India

**Author notes:** Corresponding author: Senior Principal Scientist, Pharmacology Division, CSIR-Central Drug Research Institute, Lucknow, UP, India-226031. Equal contribution (Shakti Prakash, Venkatesh Boya).

**Keywords:** Cardiac hypertrophy, Cardiomyocytes, KIF1C, Proliferation, YAP, YWHAG

## Abstract

**Background:** The mammalian heart exhibits a transient regenerative capacity that rapidly diminishes within the first week after birth, coinciding with the terminal exit of cardiomyocytes from the cell cycle and their subsequent maturation. Although neonatal cardiac regeneration has been extensively studied in the context of injury and tissue loss, it remains unclear how neonatal hearts respond to pathological hypertrophic stimuli. Comparing responses to hypertrophy in regenerative and non-regenerative hearts offers a unique opportunity to determine whether regenerative capacity protects against pathological remodelling and to identify the developmental mechanisms linking cardiomyocyte proliferation, hypertrophy, and cardiac function.

**Methods:** To determine whether insufficient cardiac regeneration contributes to the progression of cardiac hypertrophy in neonatal mice, we used neonatal mouse hearts at regenerative (postnatal day 1, P1) and non-regenerative (postnatal day 8, P8) stages and exposed them to hypertrophic stimuli (isoproterenol or angiotensin II) for 7 days. AAV9- and AAV6-mediated KIF1C overexpression studies were performed in vivo and in primary neonatal mouse cardiomyocytes, respectively, to investigate the functional role of Kinesin Family Member 1C (KIF1C). Confocal microscopy was used to assess proliferation markers, subcellular localisation, and its interacting partners.

**Results:** Regenerative P1 hearts maintained normal cardiac function and showed limited pathological remodelling following stress, whereas non-regenerative P8 hearts developed hypertrophy and fibrosis. Transcriptomic analysis identified KIF1C as a candidate regulator linked to proliferation. AAV9-mediated overexpression of *Kif1c* in non-regenerative pups enhanced cardiomyocyte proliferation, improved cardiac function, and reduced hypertrophic remodelling. Mechanistically, protein interaction studies showed that KIF1C interacts with the scaffold protein YWHAG (14-3-3γ) and modulates Hippo–YAP (Yes-associated protein) signalling, thereby promoting YAP activation and inducing cardiomyocyte proliferation.

**Conclusions:** Our findings identify KIF1C as a novel regulator of cardiomyocyte proliferation, protecting the heart from hypertrophic remodelling by modulating YWHAG-YAP signalling. These results highlight KIF1C as a potential therapeutic target for enhancing cardiac repair following cardiac injury.

**Clinical Implications:** The adult mammalian heart has limited cardiomyocyte proliferative potential, making it more susceptible to cardiac injury. Strategies that safely promote cardiomyocyte proliferation could help to preserve cardiac structure and function following injury. In our study, we demonstrated that restoring KIF1C expression in the non-regenerative hearts increased cardiomyocyte proliferative activity and was associated with reduced pathological hypertrophic remodelling and improved cardiac function. These findings disclose that the restoration of cardiomyocyte proliferative capacity could serve as a potential therapeutic approach for limiting pathological cardiac remodelling

## Introduction

Cardiac hypertrophy represents a primary adaptive response to increased hemodynamic load and a major antecedent of heart failure^1,2^. Pathological hypertrophy caused by pressure or volume overload leads to maladaptive remodelling, characterised by increased cardiomyocyte (CM) size, fibrosis, and progressive cardiac dysfunction^1,3^. The process is exacerbated by the limited regenerative capacity of cardiomyocytes in the adult mammalian heart, as injured myocardium is largely replaced by fibrotic scar tissue instead of newly formed cardiomyocytes^4,5, 6^. In contrast, neonatal mammalian hearts retain a transient regenerative window during early postnatal life, characterised by robust cardiomyocyte proliferation and complete functional recovery after injury^5,7^. This regenerative competence is rapidly lost following birth, coinciding with exposure to an oxygen-rich environment and oxidative stress^8^, a metabolic shift from glycolysis to fatty acid oxidation^9^, and activation of cell cycle inhibitory pathways^10^. However, the mechanisms behind the postnatal loss of proliferative capacity remain obscure in cardiovascular regenerative biology. Therefore, here we aimed to identify the molecular mechanisms that govern the transition from regenerative to non-regenerative states.

Kinesin Family Member 1C (KIF1C) is a microtubule-based motor protein belonging to the kinesin-3 family, classically known for its role in organelle and vesicular transport along microtubules^11,12^. KIF1C is extensively expressed across various tissues, with particularly high levels in the heart and skeletal muscle, suggesting a critical role in intracellular transport and potential significance in cardiac biology^11^. A recent study has shown that KIF1C is a critical component of a cardiac-specific HLHS-associated gene network regulated by ribosomal proteins that supports the cardiomyocyte cell cycle^13^. Emerging evidence suggests that KIF1C performs broader functions beyond cargo trafficking, particularly in regulating cytoskeletal dynamics, cell migration, nuclear positioning during skeletal muscle differentiation and related processes that support proliferation and tissue remodelling^11,14,15^. KIF1C facilitates cytoskeletal remodelling through microtubule organisation and stabilisation of dynamic microtubule networks^16^. During the regenerative process, such cytoskeletal rearrangements are essential for cardiomyocyte dedifferentiation, sarcomere disassembly, and subsequent cell cycle re-entry^5,17^. Microtubule remodelling is vital for accurate chromosomal positioning, mitotic spindle formation, and cytokinesis all together are essential for cell proliferation^18,19^. However, the role of KIF1C in establishing a structural framework for cardiomyocyte proliferation during regeneration remains unknown. It is plausible that KIF1C may facilitate microtubule dynamics, thereby contributing to a favourable cellular environment.

Our findings demonstrate that KIF1C expression is elevated during the proliferative phase, and when overexpressed in the non-regenerative phase (P8), it shifts the cardiac phenotype to resemble that of the proliferative phase. Additionally, we identified that proliferation is regulated through an interaction between KIF1C and YWHAG (14-3-3γ), a multifunctional scaffold protein controlling proliferation and cytoskeletal organisation^20^. Through this interaction, KIF1C facilitates the nuclear translocation of YAP, a key effector of the Hippo pathway that promotes cardiomyocyte proliferation and regenerative growth^21,22^. Collectively, these findings highlight the therapeutic potential of targeting the KIF1C–YWHAG–YAP signalling axis to restrain maladaptive cardiac hypertrophy and promote endogenous cardiomyocyte proliferation, offering a promising avenue in cardiovascular regenerative biology.

## Methods

### Experimental animals

Animal work conducted in this study has been approved by the Institutional Animal Ethics Committee (IAEC) of the Central Drug Research Institute (CDRI) following the guidelines of the Committee for Control and Supervision of Experiments on Animals (CPCSEA), New Delhi, Government of India, with IAEC numbers (IAEC/2021/85, IAEC/2025/83 and IAEC/2025/84). All animal experiments were conducted in accordance with the ARRIVE guidelines. All the animal procedures performed conform to the guidelines from Directive 2010/63/EU of the European Parliament on the protection of animals used for scientific purposes. Timed-pregnant C57BL/6J mice were used to deliver pups for isoproterenol and angiotensin II treatment on 1-day-old (P1; regenerative) and 8-day-old (P8; non-regenerative) neonatal mice. Neonatal C57BL/6J mice pups were used to isolate neonatal mouse cardiomyocytes (NMCMs). Mice were housed in a 12 h light/dark cycle in a temperature-controlled room in the National Animal Research Centre of CDRI, with free access to water and food. Sex was not determined for neonatal pups. Adult mice were euthanised by injecting urethane (Sigma, U2500-500G) (1.5 g/kg, intraperitoneal). All the neonatal pups were euthanised by decapitation, and the hearts were isolated for histological and molecular analyses.

### Cell lines

All cells were cultured at 37 °C with 5% CO_2_. NMCMs were cultured in Dulbecco’s Modified Eagle’s Medium (Gibco, #3066199) with 10% fetal bovine serum (Gibco, #10270-106) and 1% penicillin/streptomycin (HIMEDIA, A018-5X100ML). HEK 293T (ATCC, CRL-3216) cells were cultured in DMEM with 10% FBS and 1% penicillin/streptomycin.

### Generation of cardiac hypertrophic model

To induce cardiac hypertrophy in pups, either 15 mg/kg isoproterenol hydrochloride (Sigma, I5627-25G) or 50 µg/kg angiotensin II (Sigma, A9525-50MG), prepared in PBS, was administered subcutaneously to the regenerative and non-regenerative C57BL/6 pups for 7 days. Neonatal control animals received an equivalent volume of PBS following the same injection schedule.

### Echocardiographic analysis

To assess the functional and structural characteristics of the heart, isoflurane (2-4% by flow) mixed with oxygen was used to anaesthetise the pups, which were placed in a supine position on the thermostatically controlled pad. Ultrasound gel (Medichem, India) was applied to the depilated chest area of P8 and P15 pups, and echocardiography was performed to assess the left ventricular wall using a VEVO 1100 (Visual Sonics, Canada). All the animals were scanned for their cardiac function using the parasternal short axis (PSAX) view with the help of an MS550 transducer. Respective cine loops of all the imaged animals were analysed for cardiac functional parameters like left ventricular ejection fraction (EF), fractional shortening (FS), diastolic and systolic diameter and volume using VEVO LAB software.

### Histological staining and analyses

Postnatal pups were sacrificed, and hearts (mid-ventricular region) were harvested and fixed in 4% paraformaldehyde in PBS. After 72 h of fixation, samples were processed in 70%, 90%, and absolute ethanol, followed by 1 h xylene washes, and embedded in paraffin wax. For Hematoxylin (Invitrogen, 008011) and Eosin (Sigma, E4382-100G) staining, samples were embedded in paraffin wax, sectioned at 5 µm intervals, and stained with H&E and Picrosirius Red (365548-5G) staining according to IHC World protocols. For each heart, 4–5 representative images were captured at 20X or 40X magnification using a Leica DMI 5000 (Leica Microsystems, USA) and quantified using ImageJ software.

### Immunofluorescence staining and analyses

Postnatal mouse hearts were embedded in OCT compound, and sections (mid-ventricular region of LV) were obtained at 6 µm intervals using a cryotome. Cryosections were fixed in 4% Paraformaldehyde (Sigma, 158127) and incubated at room temperature for 20 min. Sections were washed with PBS 3X for 5 min and permeabilised with 0.3% Triton X-100 for 30 min. Afterwards, the sections were blocked with 5% BSA (Amresco, EC#232-936-2) for 45 min and incubated overnight at 4 °C with the primary antibody in a humidified chamber. The sections were washed with PBST three times, followed by incubation with the secondary antibody for 1 h at room temperature. Slides were washed with PBST thrice and mounted in mounting medium containing DAPI. Slides were scanned using a confocal microscope (Olympus BX61-FV1200-MPE). For each heart, 4–5 representative images were captured at 40X or 60X magnification. The numbers of pHH3-positive, AKB-positive, and nuclear YAP-positive cardiomyocytes per microscopic field were quantified using ImageJ software. Primary and secondary antibodies used in the manuscript are provided in the supplementary file (Table S2).

### Western blotting

The left ventricle of regenerative and non-regenerative pups was excised and homogenised in mammalian cell lysis buffer (Gbiosciences, #786-1673). Tissue lysate was centrifuged for 15 min at 11000 rpm at 4 °C; supernatant was collected and denatured using Laemmli buffer at 95 °C for 10 min. The detailed procedure was followed as per the protocol described previously^23^. Primary and secondary antibodies used in the manuscript are provided in the supplementary file (Table S2). Western blot data were quantified using ImageJ, and graphs were prepared using GraphPad Prism 8.0.

### cDNA Synthesis and qPCR

RNA was isolated using TRIzol as described previously^24^. cDNA was synthesised using the Revert Aid First Stand cDNA synthesis kit (Thermo Scientific, K1622) using RNA as a template. For qPCR, 50 ng of cDNA was used to amplify the gene of interest using specific primers mentioned in the supplementary materials (Table S1) and SYBR Green master mix (Applied Biosystems, A25742). qPCR data were quantified, and graphical images were obtained using GraphPad Prism 8.0.

### RNA sequencing

The extracted heart tissue from regenerative and non-regenerative pups treated with Ang II and their controls was frozen immediately. Total RNA was extracted using the RNAiso Plus (TaKaRa, 9108) according to the manufacturer’s protocol. Samples with a high RNA integrity number (>8) were used for library construction. 100 ng of total RNA was used for each sequencing library. Two replicates of animals for each group were sequenced. To minimise batch variation in library preparation and sequencing, samples were collected and sequenced in the largest feasible group size, and the same individuals performed the sequencing. RNA sequencing was performed using the Illumina NovaSeq 6000 platform. The quality of the sequencing data was assessed using FastQC and MultiQC. The human reference genome (GRCh38) was retrieved from the iGenomes database and indexed using Bowtie2-build with default parameters. Differentially expressed genes (DEGs) were identified based on an absolute log2 fold change of ≥1, corresponding to a minimum two-fold change in gene expression, and an FDR-adjusted p-value of <0.05 using iDEP. Gene Ontology (GO) enrichment analysis was performed using shinyGO with an FDR of < 0.05.

### Neonatal mouse cardiomyocyte isolation

Primary cardiomyocytes were isolated from 1- to 2-day-old C57BL/6J mouse neonates. Neonatal mice were anaesthetised by hypothermia on ice and euthanised by decapitation before heart excision for primary cardiomyocyte isolation. A small incision was made in the chest, and hearts were excised and digested with Collagenase Type II (Gibco, 10738473) at 1 mg/mL at 37 °C. Digested cells were centrifuged and resuspended in DMEM containing 10% FBS and penicillin/streptomycin. Resuspended cells were subsequently plated in 10 cm dishes and cultured in a cell culture incubator (LEEC) at 37 °C with 5% CO_2_ for 90 min. Non-adherent CMs were collected and counted using a hemocytometer. CMs were seeded in gelatin-coated cell culture plates with DMEM and 10% FBS and incubated at 37 °C for 48 h. Cells were washed with PBS, and fresh DMEM medium with 1% FBS was added. CMs were transduced with AAV6-*Kif1c* at an MOI of 0.1–1*10^5^ and cultured for 3-4 days. For each well, 4–5 representative images were captured at 60X magnification, and the number of positive pHH3 CMs was quantified using ImageJ software.

### Myocardial infarction in adult mice

Coronary artery ligation was performed to induce myocardial infarction (MI) in mice. Briefly, mice were anaesthetised with a single intraperitoneal injection of a ketamine (80 mg/kg) and xylazine (Sigma, X1126-5G; 20 mg/kg) cocktail. Respiratory function was continuously monitored throughout the procedure.

A small incision (∼5 mm) was made between the fourth and fifth intercostal spaces on the left side of the chest. The intercostal muscles were carefully separated to expose the thoracic cavity. The left anterior descending (LAD) coronary artery was visualised and ligated approximately 3 mm distal to its origin using an 8–0 silk suture. Successful occlusion was confirmed by immediate paling of the anterior wall of the left ventricle, indicating cessation of blood flow. This visual confirmation also allowed identification and exclusion of animals with incorrect vessel ligation. Following the procedure, the chest was closed, and mice were allowed to recover on a heating pad to maintain body temperature. Sterile gauze soaked in 5% povidone-iodine (Betadine) was applied to the surgical site to minimise contamination. Postoperative analgesia was provided using pentazocine lactate (10 mg/kg/day, subcutaneously), and prophylactic antibiotic treatment was given (Ampicillin, 50 mg/kg, intramuscularly) to prevent the risk of infection.

Sham-operated mice underwent an identical surgical procedure, including thoracotomy and exposure of the LAD, but without ligation of the coronary artery.

### Cloning and transfection

The *Ywhag* gene was amplified and subsequently cloned into pCMV6-AC-GFP (Origene, MG215902), flanked by SgfI (Thermo Scientific, FD2094) and MluI (Thermo Scientific, FD0564) restriction sites. The details of the cloning primers are provided in the supplementary material (Table S1). The resultant pCMV6-AC-YWHAG-GFP construct (Fig. S5B) was transfected into 70%-80% confluent primary mouse cardiomyocytes using Lipofectamine 3000 (Thermo Fisher Scientific, L3000-008). The KIF1C PcDNA3.1-C-(K)-DYK plasmid (GenScript, 0Mu20955) was transfected into 70%-80% confluent primary mouse cardiomyocytes using Lipofectamine 3000 for 8 h, followed by culturing in DMEM with 10% FBS and 1% P/S. Following 48 h of transfection, cells were fixed in 4% PFA and further processed for immunostaining for localisation studies. Images were captured using a confocal microscope (Olympus BX61-FV1200-MPE).

### Adeno-associated virus (AAV) production

The *Kif1c* gene was subcloned from the PcDNA3.1-C-(K)-DYK (GenScript, 0Mu20955) into the AAV-CMV plasmid, flanked by the SalI and BglII restriction sites. The details of the cloning primers are provided in the supplementary material (Table S1). Adeno-associated viruses were produced by transfecting the HEK293T cells with the AAV plasmid and helper plasmid using PEI Max 40,000 (PolySciences, USA). The detailed procedure was followed as per the protocol described previously^25^. We employed two adeno-associated virus (AAV) serotypes, AAV9 and AAV6, for *in vivo* and *in vitro* experiments, respectively. We selected AAV9 for *in vivo* studies because of its well-established cardiac tropism and high transduction efficiency in cardiomyocytes. In contrast, AAV6 was used for *in vitro* experiments because of its efficient transduction of cultured cardiomyocytes, since AAV9 generally exhibits comparatively lower transduction efficiency under standard *in vitro* culture conditions^26^. For *in vivo* gene delivery, three-day-old (P3) mouse pups received a subcutaneous injection of AAV9 at a dose of 2 × 10¹¹ viral particles per pup, as previously described^27^.

### Cell size measurements

OCT-embedded frozen heart tissues were sectioned transversely (mid-ventricular region of LV) at a thickness of 6 µm using a cryostat and fixed in 4% PFA for 20 minutes at room temperature, followed by 2 washes with PBS. Permeabilised sections with PBS containing 0.1% Triton X-100 at RT for 20 minutes. Sections were labelled with wheat germ agglutinin (Invitrogen, W11261) and DAPI (HIMEDIA, TC229-5MG) for 45 minutes at RT and washed with PBST twice. The sections were mounted in an antifade mounting medium (F6182-20ML). Micrographs were captured using a 20X objective (4-5 images per heart) on a Leica DMI 6000 B (Leica Microsystems, USA). Cell size was calculated from more than 200 cells for each section using ImageJ software.

### Proximity Ligation Assay (PLA)

Duolink PLA reagent kit was procured from Merck (DUO92007). NMCMs were seeded on a coverslip in 48-well culture plates. Cells were fixed in 4% PFA for 20 min at room temperature. The rest of the protocol was followed as per the manufacturer’s instructions. Images were captured at 60X using a confocal microscope

### Co-immunoprecipitation

Cardiac tissue was harvested and lysed in ice-cold mammalian lysis buffer supplemented with protease inhibitors (Roche, #05 892 988 001). Protein concentration was determined, and 500 µg of total lysate was incubated with anti-YWHAG antibody overnight at 4 °C with gentle rotation. Subsequently, 40 µL of Dynabeads Protein G (Invitrogen, 10003D) was added and incubated for 4 h at 4 °C to capture immune complexes. Beads were washed three times with lysis buffer using a magnetic rack. Bound proteins were eluted in 2× SDS sample buffer containing β-mercaptoethanol and boiled at 95 °C for 15 min. Samples were subjected to SDS–PAGE and immunoblotted with anti-KIF1C antibody. IgG immunoprecipitation was performed in parallel as a negative control. Primary and secondary antibodies used are provided in the supplementary file (Table S2).

## Statistical analysis

GraphPad Prism 8.0 software was employed for the statistical analysis. Statistical significance was determined using one-way ANOVA, followed by Dunnett’s multiple comparison test involving more than 2 groups. For experiments related to primary cardiomyocytes, we used unpaired Student’s *t*-test. Values were expressed as the mean ± SEM, and significant differences between experimental groups were indicated by *\*P*<0.05*; **P*<0.01; *\*\*\*P*<0.001; *\*\*\*\*P*<0.0001.

## Results

### Non-regenerative hearts exhibit cardiac dysfunction accompanied by enhanced myocardial injury

To evaluate the cardiac regenerative potential of regenerative (R) and non-regenerative (NR) mouse hearts during hypertrophic stress, we induced cardiac hypertrophy by administering isoproterenol (ISO) or angiotensin II (Ang II) to 1-day-old (P1; regenerative) and 8-day-old (P8; non-regenerative) neonatal mice for a period of seven days (Fig. 1A). Following treatment, transthoracic echocardiography was performed to assess cardiac function in both the R and NR hearts. In the NR hearts, there was a significant reduction in ejection fraction (EF) and fractional shortening (FS) compared to regenerative hearts, indicating compromised systolic function. Furthermore, NR hearts had significantly enlarged systolic and diastolic LV internal diameters, suggesting ventricular dilation and impaired contractility (Fig. 1B-K).

**Fig. 1.**
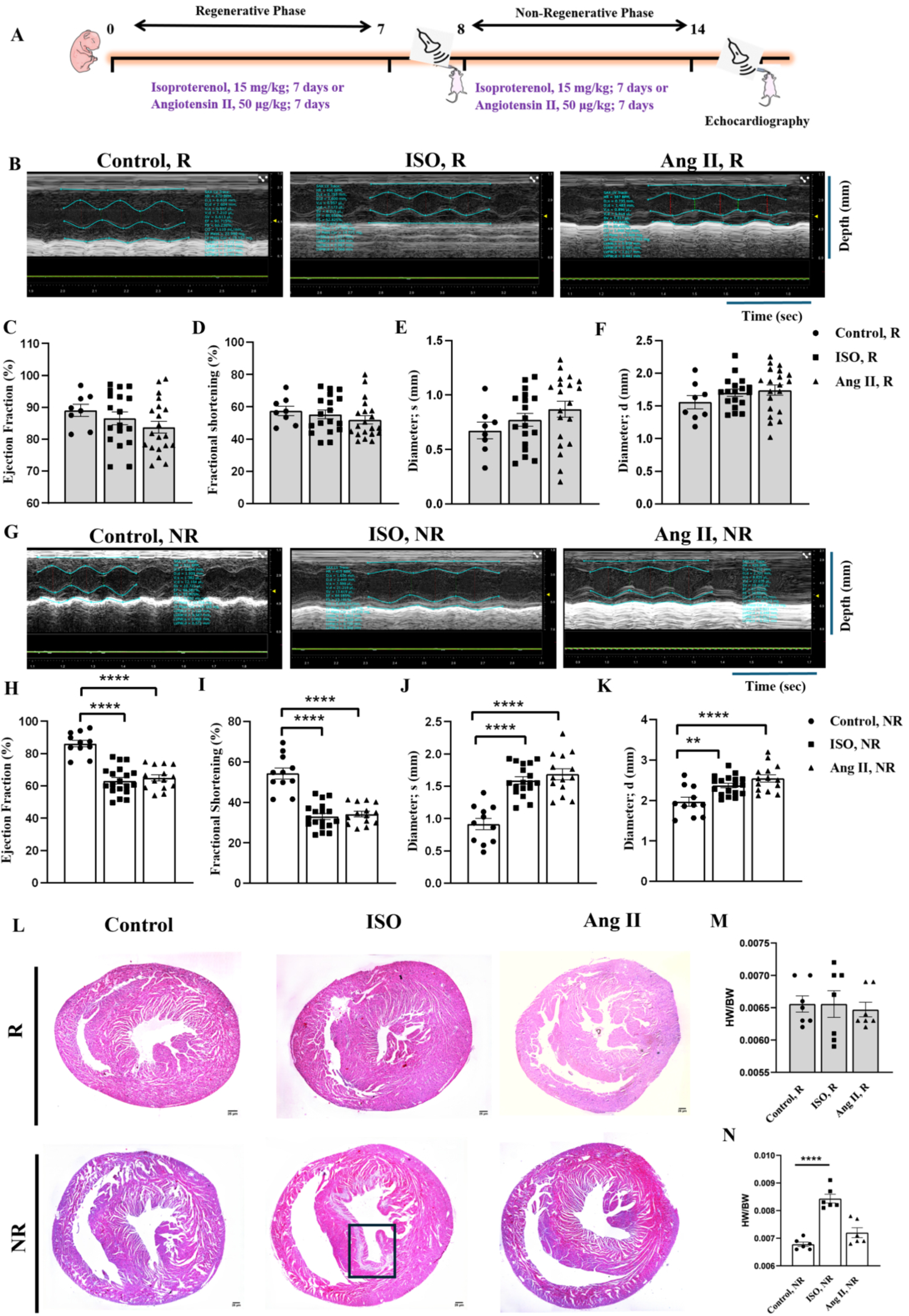
Differential cardiac remodelling in regenerative (R) versus non-regenerative (NR) neonatal mouse hearts following hypertrophic stress. **(A)** Schematic representation of the treatment regimen for ISO or Ang II-induced cardiac hypertrophy in R and NR C57BL/6 mice. **(B)** M-mode Echocardiographic images of the left ventricle (LV) in a regenerative (R) heart. Graphical representation of **(C)** Ejection Fraction (EF), (D) Fractional Shortening (FS), **(E)** Diameter (systolic), and **(F)** Diameter (diastolic) in a regenerative heart (R), n = 8 (Control), n = 18 (ISO), and n = 20 (Ang II) pups. **(G)** M-mode Echocardiographic images of the left ventricle (LV) in a non-regenerative (NR) heart. Graphical representation of **(H)** Ejection Fraction (EF), **(I)** Fractional Shortening (FS), **(J)** Diameter (systolic), and **(K)** Diameter (diastolic) in non-regenerative hearts, n = 11 (Control), n = 18 (ISO), and n = 14 (Ang II) mouse pups. **(L)** Hematoxylin and eosin-stained bright-field images of regenerative and non-regenerative heart sections. Representative photomicrographs were captured at 5X magnification [Scale bar: 10 μm; n = 3 per group for R and 4 per group for NR]. **(M)** Graphical representation of the HW/BW ratio in R pups, n = 7 per group. **(N)** Graphical representation of the HW/BW ratio in NR pups, n = 6 per group. Data are represented as mean ± SEM. Statistical differences were determined by one-way ANOVA followed by Dunnett’s multiple comparison test; **P<0.01; ****P<0.0001.

Additionally, histological analyses demonstrated a significant increase in myocardial injury and a higher heart weight-to-body weight (HW/BW) ratio in NR hearts, suggesting maladaptive hypertrophic remodelling. In contrast, the regenerative hearts maintained normal HW/BW ratios and exhibited negligible myocardial injury, suggesting an adaptive and reversible hypertrophic response (Fig. 1L-N). Picrosirius staining indicated increased fibrosis in NR hearts subjected to isoproterenol or angiotensin II treatment, while R hearts demonstrated minimal or no fibrotic deposition (Fig. S1A-D). These data underscore a significant disparity in structural and functional remodelling responses between regenerative and NR hearts, emphasising robust regenerative and cardioprotective mechanisms during the early postnatal period (regenerative phase).

### Regenerative hearts exhibit reduced fetal remodelling genes and increased cardiomyocyte proliferation

Pathological cardiac hypertrophy is characterised by an increase in cardiomyocyte size and reactivation of fetal gene programs^28^. To assess the differential fetal remodelling genes between the R and NR phases of the heart, we measured protein expression of key hypertrophic markers, atrial natriuretic peptide (ANP) and β-myosin heavy chain (β-MHC). Compared to R hearts, the NR hearts showed significantly increased expression of both ANP and β-MHC, indicating reactivation of fetal remodelling genes during pathological remodelling (Fig. S2A-F).

To evaluate cell size, we performed WGA staining in both the regenerative and non-regenerative hearts following hypertrophic stimuli. Cell size assessment demonstrated a significant increase in cardiomyocyte cross-sectional area in NR hearts, suggesting a pronounced hypertrophic response to these stimuli (Fig. 2A-D). Further, immunostaining analyses revealed that the expression of cell proliferation and cytokinesis markers (Ki-67 and Aurora kinase B) was decreased in the NR groups in ISO and Ang II-treated groups compared to the R groups. (Fig. 2E-2H). Together, these findings revealed that NR hearts following administration of ISO or Ang II predominantly witness cellular enlargement rather than cardiomyocyte proliferation, reflecting a shift toward a hypertrophic and non-proliferative state.

**Fig. 2.**
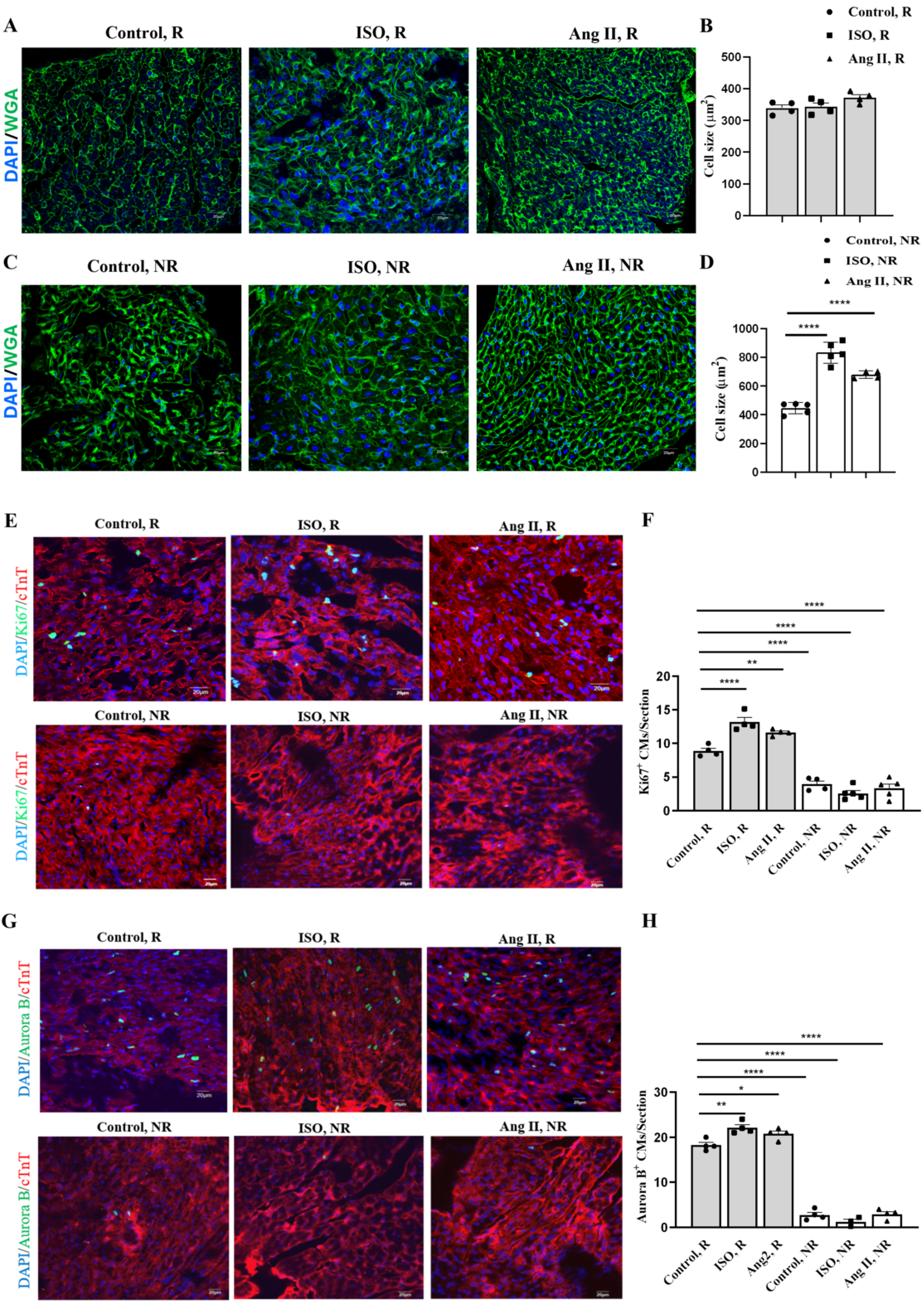
Non-regenerative hearts exhibit hypertrophy, while regenerative hearts exhibit increased proliferation. **(A and C)** Cross-sectional area in R and NR heart sections of control, ISO, and Ang II-treated pups, stained with wheat germ agglutinin. **(B and D)** Graphical representation of cell size. n = 4-5 per group. **(E)** Representative confocal microscopy images of control, ISO and Ang II-stimulated pups stained with Ki-67 (green), cTnT (red), and DAPI (blue) in R and NR pups. Images were captured at 40X magnification (scale bar, 20 μm). **(F)** Quantification of images showing Ki-67-positive cardiomyocytes per section, n = 4 per group for R and n = 4-5 per group for NR. **(G)** Representative confocal microscopy images of Control, ISO and Ang II stained for aurora B (green), cTnT (red), and DAPI (blue) in R and NR pups. **(H)** Bar graph showing aurora-positive cardiomyocytes per section, n = 4 per group for R and n = 4-5 per group for NR. Data are represented as mean ± SEM. Statistical differences were determined by one-way ANOVA followed by Dunnett’s multiple comparison test; *\*\*P*<0.01; *\*\*\*P*<0.001; *\*\*\*\*P*<0.0001.

### *Kif1c* is upregulated in regenerative neonatal hearts

After establishing a cardiac hypertrophic model validated by echocardiography, immunofluorescence, and western blot analyses, we performed transcriptome profiling of Ang II–treated hearts to delineate the global molecular alterations underlying the R and NR responses to hypertrophic stress. We specifically focused on Ang II–treated pups rather than ISO-treated ones, as Ang II is an endogenous vasoactive peptide that more accurately recapitulates physiological and pathological conditions observed in human cardiac hypertrophy. Following total RNA collection, next generation mRNA sequencing was performed to identify differentially expressed genes (DEGs) between the R and NR mouse pups treated with Ang II (Fig. 3A). The PCA plot (Fig. S3A), heat map (Fig. 3B) and volcano plot analysis (Fig. 3C) results revealed that a total of 816 upregulated and 927 downregulated genes were identified in R and NR mouse pups treated with Ang II. To understand their biological functions, we performed GO enrichment analysis, which revealed significant enrichment of genes associated with mitotic cell division, spindle organisation, and microtubule cytoskeleton organisation under Biological Processes (BP). Molecular Function (MF) and Cellular Component (CC) analyses further highlighted microtubule binding, cytoskeletal interactions, and mitotic spindle-associated components, suggesting an important role for cytoskeletal and motor protein machinery in cardiac regenerative differences. Additionally, KEGG pathway enrichment analysis revealed that upregulated genes were predominantly involved in cell replication, cell division, and motor proteins, while downregulated genes enriched pathways associated with peroxisome function, PPAR signalling, diabetic cardiomyopathy, and metabolic regulation. (Fig. 3D and E). Collectively, these findings suggest that the differences between regenerative and non-regenerative cardiac phenotypes extend beyond conventional cell-cycle-associated processes and involve microtubule-dependent organization, cytoskeletal regulation, and intracellular structural components. These observations prompted us to investigate KIF1C, a kinesin-3 family motor protein, with a log2 fold change of 1.80 and an adj. *p*-value of 0.04338 as a potential regulator of cardiac regenerative capacity. Further, we validated the highly upregulated and downregulated genes identified in sequencing data by qPCR and found decreased mRNA expression of *Kif1c* in NR hearts following ISO or Ang II treatment compared to controls, indicating it as a candidate gene having a pro-proliferative role (Fig. 3F and 3G). Likewise, reduced protein expression was observed in NR hearts following ISO or Ang II treatment (Fig. 3H-K). Consistently, KIF1C expression was also reduced in myocardial infarction (MI) samples compared to controls in adult mouse hearts (Fig. S3E and F). Together, these data suggest that KIF1C may play an important role in inducing proliferation in cardiac tissue.

**Fig. 3.**
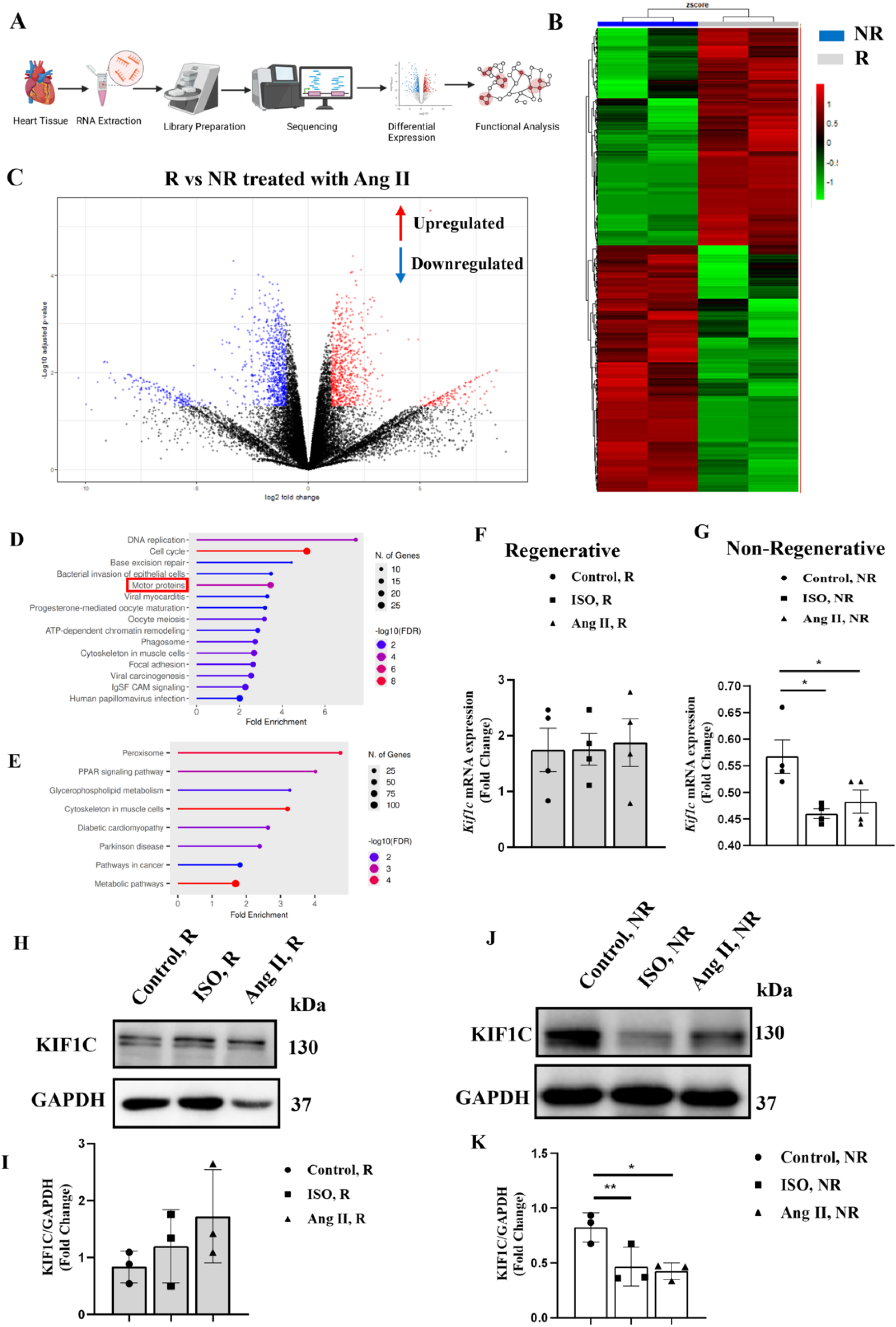
Ang II–driven transcriptomic analysis identifies *Kif1c* as a potential pro-proliferative candidate gene. **(A)** Schematic representation of key steps involved in mRNA profiling and its analysis. **(B)** Heat map showing the differential gene expression pattern in R and NR pups treated with Ang II [Colour scale: green (downregulated), black (no change), and red (upregulated)]. **(C)** Volcano plots depicting differential gene expression patterns between R and NR-treated Ang II pups. The downregulated and upregulated genes are shown in blue and red [log2 Fold change >1 for upregulated and < 1 for downregulated genes, P < 0.05], n = 2 per group. **(D)** GSEA-based KEGG analysis of Upregulated and **(E)** downregulated differentially expressed genes (DEGs) identified between R and NR Ang II–treated pups to evaluate enriched pathways, as predicted using ShinyGO. **(F and G)** qPCR validation of *kif1c* identified by RNA-seq analysis in R and NR pups treated with ISO and Ang II, n = 4 per group. **(H and I)** Western blot analysis of KIF1C in R and NR mouse pups. **(J and K)** Densitometry of KIF1C in R and NR pups, n = 3 per group. Data are represented as mean ± SEM. Statistical differences were determined by One-Way ANOVA followed by Dunnett’s multiple comparison test; *\*P*<0.05; *\*\*P*<0.01.

### *Kif1c* overexpression induces proliferation in neonatal mouse cardiomyocytes

Since KIF1C expression was reduced in the ISO and Ang II-induced NR heart, it may represent a potential candidate for inducing cardiomyocyte proliferation. To ascertain this, we overexpressed *Kif1c* in neonatal mouse cardiomyocytes (NMCMs) using AAV6-mediated gene delivery. Cloning of *Kif1c* into an AAV containing the CMV promoter was confirmed through enzymatic digestion (Fig. S4A and B). Overexpression of *Kif1c* was confirmed through immunoblot analysis. Notably, *Kif1c* overexpression in NMCMs resulted in higher expression of the proliferation markers, including Proliferating cell nuclear antigen (PCNA) and phospho-Histone H3 (pHH3), than in the AAV6 control NMCMs (Fig. 4A-E). Furthermore, immunofluorescence analysis of proliferation markers such as phospho-Histone H3 (pHH3) showed markedly elevated levels in *Kif1c*-overexpressing NMCMs compared with the control NMCMs (Fig. 4F and G). These results suggest that KIF1C may have a pro-proliferative function in cardiomyocytes.

**Fig. 4.**
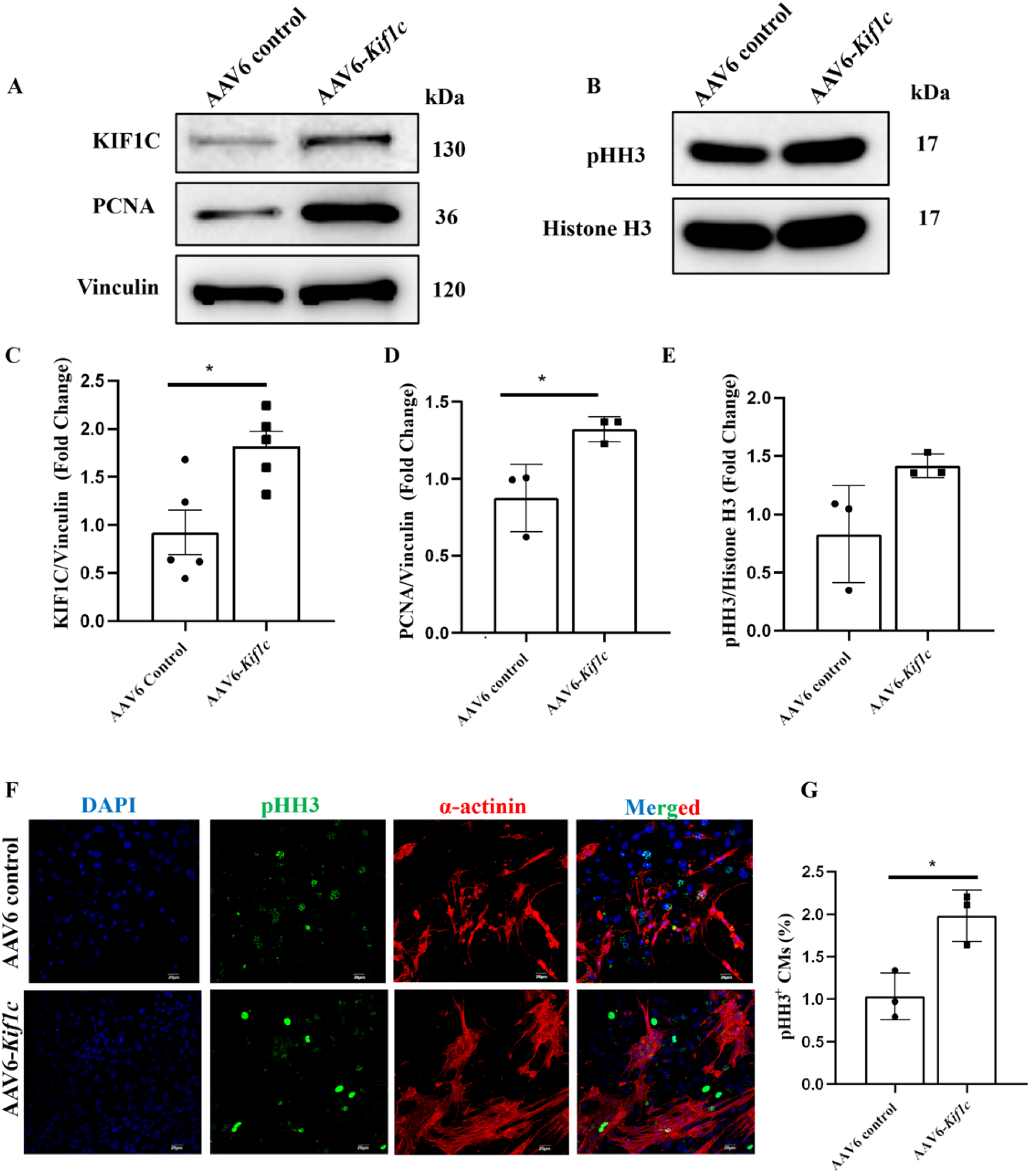
AAV6-mediated overexpression of *Kif1c in* NMCMs. **(A and B)** Western blot analysis of KIF1C, PCNA and pHH3 in AAV6-*Kif1c-*overexpressing samples and their AAV6 control. **(C-E)** Densitometric analysis of KIF1C, PCNA and pHH3 in AAV6-*Kif1c-*overexpressing samples and their control. For KIF1C, n = 5 per group; for PCNA and pHH3, n = 3 per group. **(F)** Representative confocal microscopy images of control and AAV6-*Kif1c*-overexpressing mouse primary cardiomyocytes stained with pHH3 (green), α-actinin (red), and DAPI (blue). Images were captured at 60X magnification (scale bar, 20 μm). **(G)** Graphical representation of pHH3 in AAV6-*Kif1c*-overexpressing samples and their AAV6 control, n = 3 (control) and n = 3 (AAV6-*Kif1c*). Data are represented as mean ± SEM. Statistical differences were assessed using unpaired Student’s *t*-test; *\*P*<0.05.

### AAV9-mediated *Kif1c* overexpression improves cardiac function and reduces injury in non-regenerative pups

After confirming the pro-proliferative role of KIF1C in NMCMs *in vitro*, we next investigated its functional relevance *in vivo*. For subsequent gain-of-function studies, we selected the ISO induced cardiac hypertrophy model because it produced more robust and consistent pathological phenotypic changes than Ang II treatment. The pronounced cardiac hypertrophy and associated pathological alterations observed following ISO administration provided a more suitable experimental setting to investigate the functional significance of KIF1C overexpression in the non-regenerative heart. We performed a gain-of-function study by pre-injecting AAV9-*Kif1c* subcutaneously in neonatal mice on postnatal day 3, followed by ISO administration from postnatal day 7 for a duration of 7 days (Fig. 5A). Echocardiographic analysis demonstrated significant improvement in cardiac function in AAV9-*Kif1c*+ISO compared to AAV9+ISO-treated non-regenerative mouse pups, as indicated by improved fractional shortening and ejection fraction, reflecting functional rescue of cardiac function. We also observed a reduction in left ventricular diameter during both systole and diastole in AAV9-*Kif1c*+ISO compared to AAV9+ISO-treated NR mice. (Fig. 5B-F). The heart weight-to-body weight (HW/BW) ratio was significantly reduced in AAV9-*Kif1c*+ISO-treated mice compared with AAV9+ISO-treated NR mice (Fig. 5G), indicating attenuated hypertrophic remodelling. The overexpression of *Kif1c* in cardiac tissue was confirmed by immunoblot analysis (Fig. 5H and I). Histological analysis of cardiac sections revealed reduced myocardial injury in AAV9-*Kif1c*+ISO hearts compared to AAV9+ISO-treated NR mouse pups (Fig. 5J and K). Collectively, these findings indicate that *Kif1c* overexpression alleviates AAV9+ISO-induced pathological remodelling and preserves cardiac structure and function *in vivo*.

**Fig. 5.**
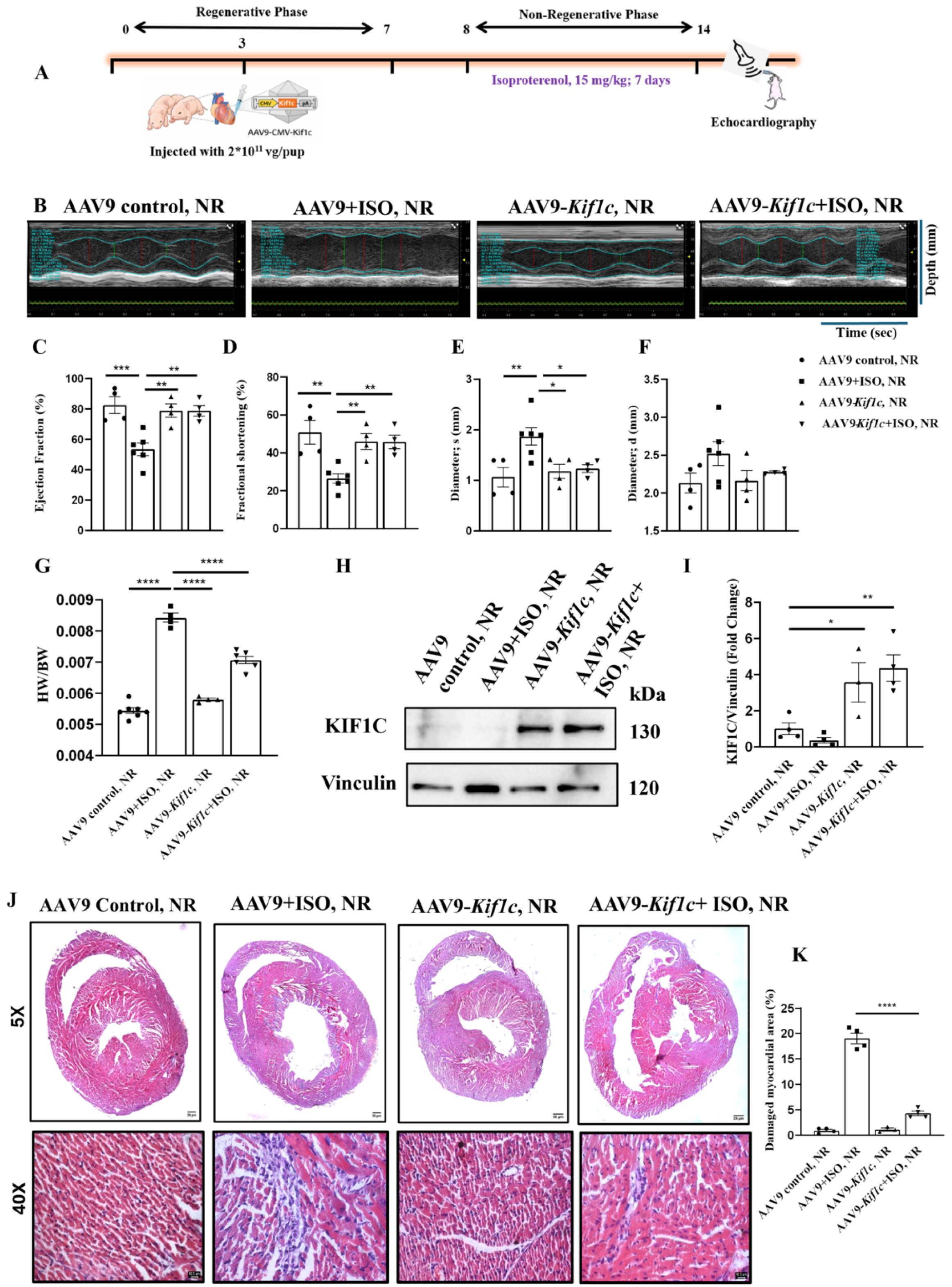
*In vivo Kif1c* overexpression preserves cardiac function and attenuates hypertrophic remodelling and myocardial injury following isoproterenol-induced stress. **(A)** Experimental design for AAV9-mediated overexpression. **(B)** M-mode echocardiographic images of the left ventricle (LV) of non-regenerative (NR) hearts in different groups. Graphical representation of **(C)** Ejection Fraction, **(D)** Fractional Shortening, **(E**) Diameter (systolic), and **(F)** Diameter (diastolic) in NR hearts, n = 4 (AAV9 Control), n = 6 (AAV9+ISO), n = 4 (AAV9-*Kif1c*), and n =4 (AAV9-*Kif1c*+ISO) mouse pups. **(G)** Heart weight-to-body weight ratio (HW/BW) of NR pups treated with AAV9+ISO, AAV9-*Kif1c,* AAV9-*Kif1c*+ISO and their AAV9 control, n = 7 (AAV9 Control), n = 4 (AAV9+ISO), n = 4 (AAV9-*Kif1c*), and n = 7 (AAV9-*Kif1c*+ISO). **(H)** Western blot analysis of KIF1C in NR pups treated with AAV9+ISO, AAV9-*Kif1c,* AAV9-*Kif1c*+ISO and their control. **(I)** Densitometry of KIF1C in NR pups treated with AAV9+ISO, AAV9-*Kif1c,* AAV9-*Kif1c*+ISO and their AAV9 control, n = 4 per group. **(J)** Hematoxylin and eosin-stained bright-field images of NR pups treated with AAV9+ISO, AAV9-*Kif1c,* AAV9-*Kif1c*+ISO and their AAV9 control. Representative photomicrographs were captured at 5x and 40x magnification. [Scale bar: 10 μm (5X) and 12.5 μm (40x); n = 4 per group]. Data are represented as mean ± SEM. Statistical differences were determined by one-way ANOVA followed by Dunnett’s multiple comparison test; *\*P*<0.05*; **P*<0.01; *\*\*\*P*<0.001*; ****P*<0.0001.

### *Kif1c* overexpression attenuates isoproterenol-induced cell-size increase and restores mitotic activity

*Kif1c* overexpression improved cardiac structure and function in ISO-induced pathological remodelling. We next performed cell-size analysis using wheat germ agglutinin (WGA) staining of cardiac sections, which revealed a significant reduction in cardiomyocyte cell size in AAV9-*Kif1c*+ISO hearts compared to AAV9+ISO-treated hearts (Fig. 6A and B), indicating attenuation of hypertrophic remodelling upon *Kif1c* overexpression. These findings suggest that KIF1C not only preserves cardiac function but also mitigates pathological cardiomyocyte hypertrophy induced by ISO in non-regenerative hearts.

**Fig. 6.**
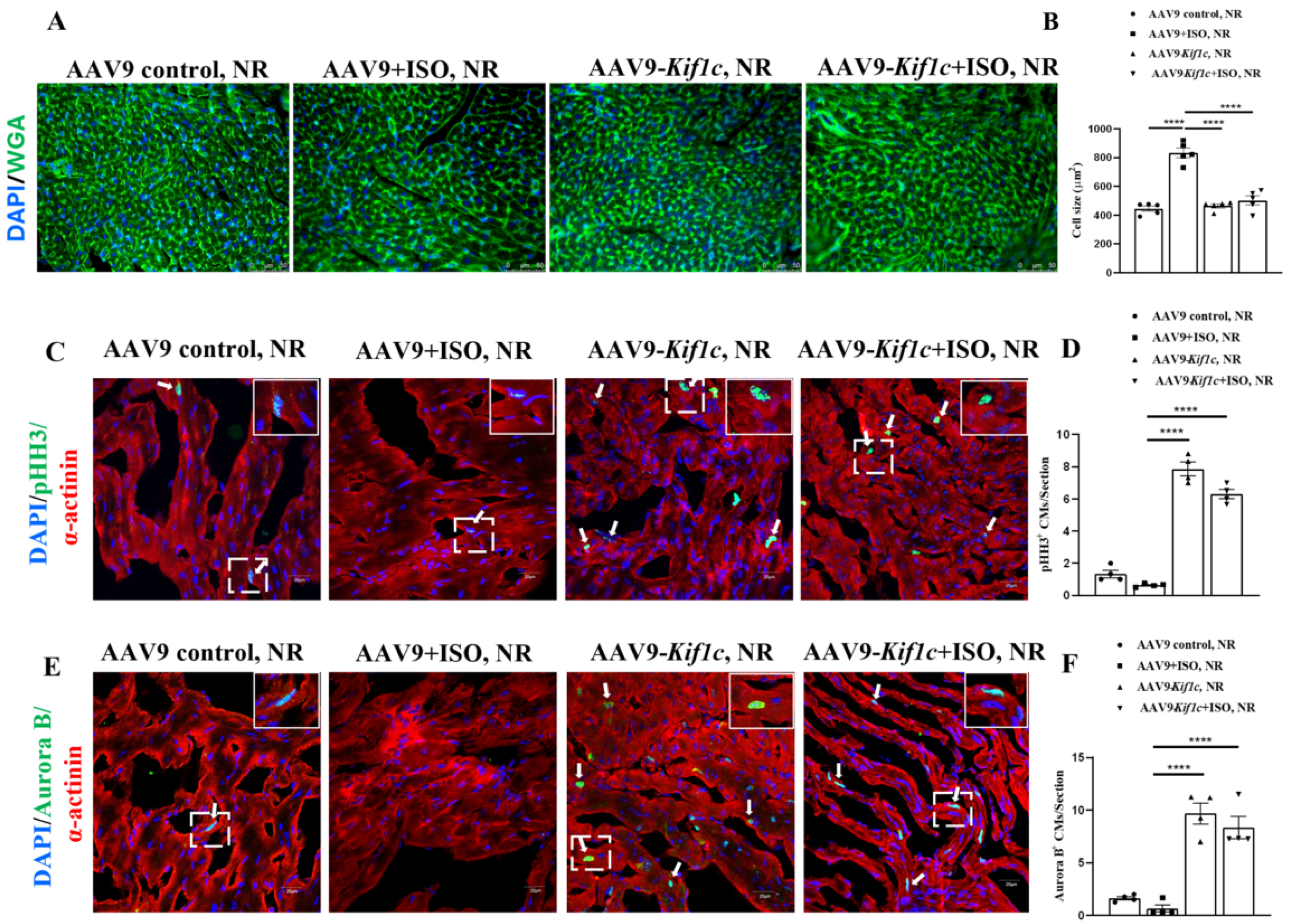
*Kif1c* overexpression attenuates cardiomyocyte hypertrophy and promotes proliferation. **(A)** WGA staining showing the cell size in NR heart sections of AAV9 control, AAV9+ISO, AAV9-*Kif1c,* and AAV9-*Kif1c*+ISO. **(B)** Graphical representation of cell-size measurements in AAV9 control, AAV9+ISO, AAV9-*Kif1c,* and AAV9-*Kif1c*+ISO, n = 5 per group. **(C)** Representative confocal microscopy images of AAV9 control, AAV9+ISO, AAV9-*Kif1c,* and AAV9-*Kif1c*+ISO stained with pHH3 (green), α-actinin (red), and DAPI (blue) in NR heart sections. Images were captured at 60x magnification (scale bar, 20 μm). **(D)** Graphical representation of pHH3-positive cardiomyocytes per section, n = 4 per group. **(E)** Representative confocal microscopy images of AAV9 control, AAV9+ISO, AAV9-*Kif1c,* and AAV9-*Kif1c*+ISO stained with Aurora B (green), α-actinin (red), and DAPI (blue) in NR heart sections. Images were captured at 60x magnification (scale bar, 20 μm). **(F)** Graphical representation of Aurora B-positive cardiomyocytes per section, n = 4 per group. Data are represented as mean ± SEM. Statistical differences were determined by one-way ANOVA followed by Dunnett’s multiple comparison test, *\*P<*0.05*; **P<*0.01*; ***P<*0.001.

Since we observed a reduced cell size, we hypothesised that KIF1C may promote cardiomyocyte proliferation. To investigate this possibility, we assessed proliferation markers and observed a significant increase in the number of phospho-histone H3 (PHH3)-positive cardiomyocytes, indicative of mitosis, along with increased Aurora B-positive cardiomyocytes, a cytokinesis marker, in AAV9-*Kif1c*+ISO hearts compared with AAV9+ISO-treated NR hearts, implying that cardiomyocytes are undergoing both mitosis and cytokinesis. (Fig. 6C-F). These results collectively indicate that *Kif1c* overexpression shifts CMs to the proliferative phase and enhances their proliferative activity.

### KIF1C interacts with YWHAG, modulating Hippo–YAP signalling

To elucidate the molecular mechanism underlying KIF1C-mediated cardiac proliferation, we aimed to identify potential interacting partners of KIF1C using the STRING database. This analysis identified YWHAG (14-3-3γ) as a potential interaction partner of KIF1C (Fig. 7A). To further investigate this interaction, we assessed the subcellular localisation of KIF1C and YWHAG in NMCMs. Primary NMCMs transfected with flag-tagged KIF1C and TurboGFP-tagged YWHAG showed that both proteins predominantly localise in the cytoplasm (Fig. 7B and C). Plasmid maps of KIF1C and YWHAG are provided in the supplementary figure (Fig. S5A and B). To validate the interaction between KIF1C and YWHAG, we performed a proximity ligation assay (PLA) in NMCMs, which confirmed the close spatial association between the two proteins (Fig. 7D). Furthermore, this interaction was validated by co-immunoprecipitation (Co-IP) using cardiac tissue lysates at endogenous protein levels (Fig. 7E). Collectively, these findings support an interaction between KIF1C and YWHAG.

**Fig. 7.**
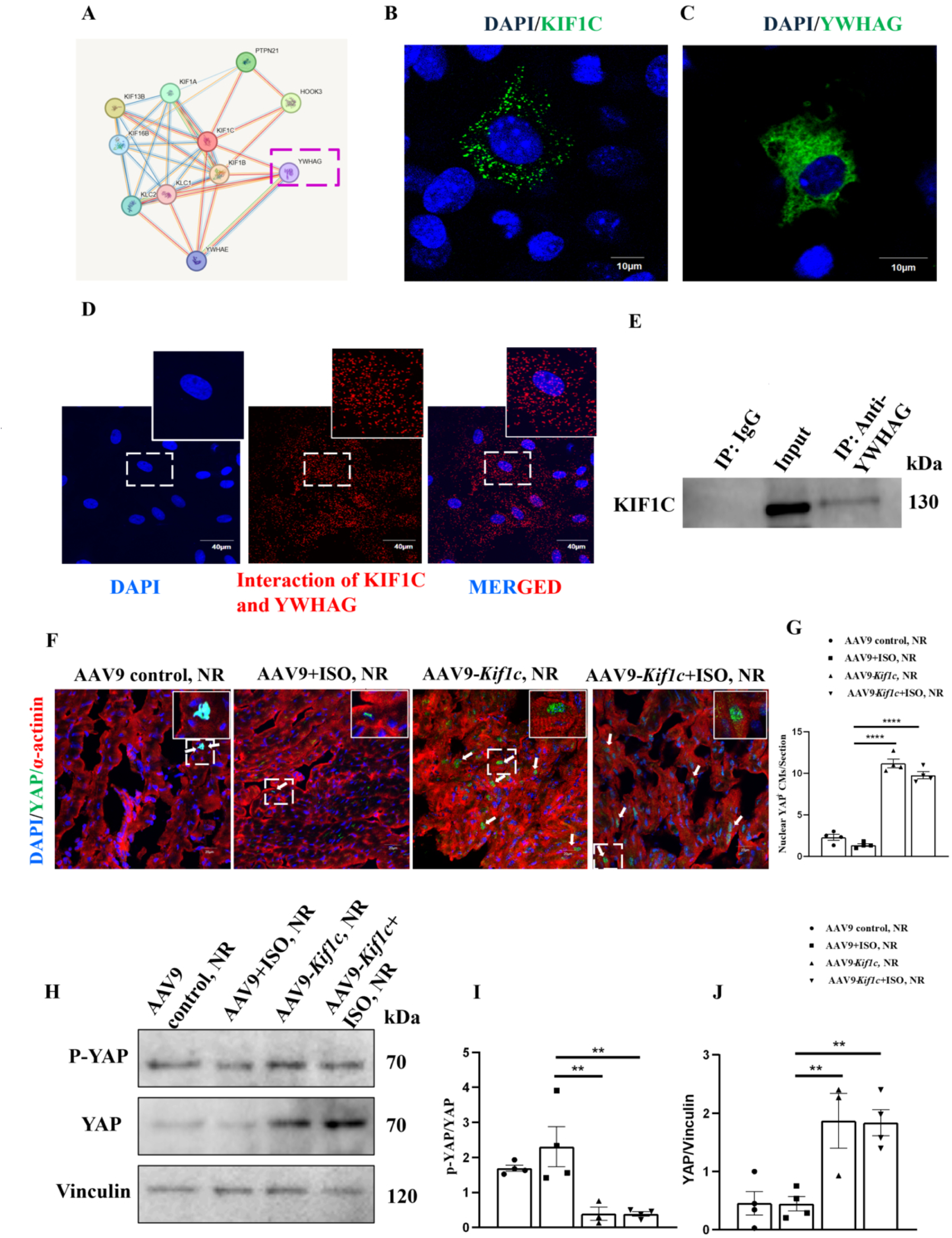
KIF1C interacts with YWHAG to modulate Hippo–YAP signalling, thereby promoting YAP activation. **(A)** Protein–protein interaction network of KIF1C predicted using the STRING database, highlighting potential functional interacting partners. **(B)** Representative fluorescence image showing cellular localisation of flag-tagged KIF1C (green) in transfected NMCMs. **(C)** Representative fluorescence image showing cellular localisation of TurboGFP-tagged YWHAG (green) in transfected NMCMs. **(D)** PLA detects KIF1C–YWHAG interaction (red) and DAPI (blue) in NMCMs, n = 3. **(E)** Cardiac tissue lysates were subjected to immunoprecipitation using an anti–YWHAG antibody, and the precipitated complexes were analysed by immunoblotting with an anti-KIF1C antibody to detect KIF1C-YWHAG interaction, n = 3. **(F)** Representative confocal microscopy images of AAV9 control, AAV9+ISO, AAV9-*Kif1c,* and AAV9-*Kif1c*+ISO stained with YAP (green), α-actinin (red), and DAPI (blue) in NR heart sections. Images were captured at 60x magnification (scale bar, 20 μm). **(G)** Graphical representation of YAP-positive cardiomyocytes per section, n = 4 per group. **(H)** Western blot analysis of p-YAP and YAP in NR pups treated with AAV9+ISO, AAV9-*Kif1c,* AAV9-*Kif1c*+ISO and their AAV9 control. **(I and J)** Densitometry of p-YAP and YAP in NR pups treated with AAV9+ISO, AAV9-*Kif1c,* AAV9-*Kif1c*+ISO and their AAV9 control, n = 3-4 per group. Data are represented as mean ± SEM. Statistical differences were assessed using an unpaired Student’s *t*-test and one-way ANOVA followed by Dunnett’s multiple comparison test; *\*\*P<*0.01; *\*\*\*\*P*<0.0001.

YWHAG belongs to the 14-3-3 family of scaffold proteins, which are known to regulate diverse cellular processes by binding phosphorylated target proteins and modulating their localisation, stability, and activity. Previous studies have demonstrated that 14-3-3 proteins regulate the Hippo pathway effector YAP by binding to its phosphorylated form and sequestering it within the cytoplasm, thus preventing its nuclear translocation and transcriptional activation of pro-proliferative genes^29,30^. The Hippo pathway effector YAP is a well-established regulator of cardiomyocyte proliferation and cardiac regeneration^25,26^. We next investigated whether KIF1C could influence YAP activity through interaction with YWHAG.

We next assessed the expression levels of phosphorylated YAP (p-YAP) and total YAP in *Kif1c*-overexpressing cardiomyocytes. *Kif1c*-overexpressing samples showed a significant reduction in phosphorylation of YAP (Ser 127), indicating inhibition of the Hippo signalling pathway. At the same time, total YAP expression was increased in *Kif1c*-overexpressing samples compared to AAV6 control (Fig. S6A-C). Likewise, *in vivo* immunofluorescence analysis revealed increased expression of nuclear YAP in AAV9-Kif1c-overexpressing mouse hearts (Fig. 7F and G). Immunoblot analysis revealed a marked reduction in phosphorylated YAP (p-YAP) levels in AAV9-*Kif1*c+ISO hearts compared to AAV9+ISO-treated samples, accompanied by an increase in total YAP expression (Fig. 7H-J). Phosphorylation of YAP promotes its cytoplasmic retention and inactivation; the observed decrease in p-YAP suggests enhanced YAP activation in the presence of elevated KIF1C. Collectively, these findings support our hypothesis that KIF1C interacts with YWHAG and modulates YAP signalling, thereby promoting cardiomyocyte proliferative activity and contributing to cardiac regenerative responses.

## Discussion

The mammalian heart demonstrates a transient regenerative capacity during the early neonatal phase, which rapidly diminishes within the first week after birth^31^. Most studies targeting neonatal cardiac regeneration have focused mainly on the response to acute myocardial injury, including apical resection, myocardial infarction, and cryoinjury. In contrast, much less is known about how the regenerative state of the neonatal heart influences its response to a pathological hypertrophic stimulus (ISO or Ang II). Notably, a prior study using neonatal transverse aortic constriction (nTAC) showed that the effects of pressure overload vary significantly depending on the developmental stage. Regenerative hearts exhibited enhanced cardiomyocyte proliferation, angiogenesis and protection from maladaptive remodelling, while non-regenerative hearts developed cardiomyocyte hypertrophy, fibrosis, and cardiac dysfunction^6^. These results imply that the newborn heart’s adaptive response to pathogenic stress is significantly influenced by its developmental stage. Here, we investigate this concept using pharmacological hypertrophic stimulation to directly compare cardiac responses during the regenerative and non-regenerative neonatal periods.

Using neonatal mouse models representing regenerative (P1) and non-regenerative (P8) stages, we showed that pathological hypertrophic stimuli induce markedly different structural, functional, and molecular responses. Our findings identify KIF1C as a novel regulator that promotes cardiomyocyte proliferation and protects against pathological remodelling through the modulation of YWHAG-mediated Hippo–YAP signalling.

Previous studies have demonstrated that neonatal mouse hearts possess a significant regenerative ability for a short period of time after birth, which is largely lost by postnatal day 7 due to the cessation of cardiomyocyte division and maturation^5^. Consistent with these findings, our results show that regenerative P1 hearts maintained normal cardiac function and exhibited minimal pathological remodelling following hypertrophic stimulation. In contrast, non-regenerative P8 hearts developed significant systolic dysfunction, ventricular dilation, and fibrosis. The increased HW/BW ratio and enhanced fibrosis observed in non-regenerative hearts indicate maladaptive hypertrophic remodelling, while regenerative hearts exhibited a more adaptive response. We did not observe substantial changes in Ang II–treated non-regenerative hearts compared with isoproterenol-treated groups, likely due to the limited duration of Ang II administration. Specifically, Ang II was administered for only 7 days, constrained by the defined experimental time window, which may be insufficient to elicit a robust hypertrophic response relative to isoproterenol.

Pathological cardiac hypertrophy is characterised by cardiomyocyte enlargement accompanied by reactivation of fetal gene expression programmes^1,2^. In agreement with this paradigm, we observed significant upregulation of classical fetal hypertrophic markers, including ANP and β-MHC, in non-regenerative hearts following hypertrophic stimulation. On the other hand, regenerative hearts revealed a significant decrease in ANP levels, with no significant changes in β-MHC stimulated with ISO and Ang II. This decreased expression might be because, during the regenerative phase, upon any injury, cardiomyocytes undergo cell division despite cardiac hypertrophy, thereby inhibiting activation of fetal gene reprogramming. These molecular changes were accompanied by an increased cross-sectional area of cardiac cells, suggesting that non-regenerative hearts respond predominantly through hypertrophic growth rather than cell proliferation. In contrast, regenerative hearts retained higher expression of cell-cycle markers such as Ki-67 and Aurora Kinase B, indicating ongoing cardiomyocyte proliferation. These findings highlight that early neonatal cardiomyocytes retain strong proliferative and regenerative capacity, which diminishes during postnatal maturation. Collectively, these observations highlight the fundamental shifts during hypertrophic stimulation between regenerative and non-regenerative neonatal hearts, where proliferative regeneration is replaced by pathological hypertrophy and functional decline of cardiac parameters in non-regenerative hearts.

Transcriptomic profiling of Ang II–treated regenerative and non-regenerative hearts revealed a significant enrichment of genes associated with cell-cycle regulation, cytoskeletal organisation, and motor protein activity. Subsequently, we identified KIF1C, a cytoskeleton-associated motor protein involved in intracellular transport^14^. Although several kinesin family members have been implicated in cell division and intracellular trafficking, their roles in cardiac regeneration remain poorly understood. Our findings demonstrate that KIF1C expression is reduced in non-regenerative hypertrophic hearts, suggesting that loss of KIF1C may contribute to impaired proliferative responses during pathological remodelling. Additionally, we observed reduced KIF1C expression in adult mice subjected to myocardial infarction compared to the control group, further supporting its potential role in maintaining cardiomyocyte proliferative capability. Functional experiments further supported a pro-proliferative role for KIF1C in cardiomyocytes. Overexpression of *Kif1c* in neonatal mouse cardiomyocytes significantly increased the expression of proliferation markers, indicating enhanced cardiomyocyte cell-cycle progression and division. *In vivo* overexpression of *Kif1c* in ISO-induced neonatal mice significantly preserved cardiac function, as evidenced by improved ejection fraction and fractional shortening. Furthermore, *Kif1c* overexpression reduced hypertrophic remodelling and reduced cell death. These findings suggest that KIF1C not only enhances cardiomyocyte proliferation but also protects against pathological structural remodelling during cardiac stress. The observed reduction in cardiomyocyte cell size and increased proliferation and cytokinesis markers (pHH3 and Aurora B) following *Kif1c* overexpression further support the notion that KIF1C phenotypically shifts the cardiomyocyte response from the hypertrophic phase to the proliferative phase.

Through protein–protein interaction analysis, we identified YWHAG (14-3-3γ) as a potential interacting partner of KIF1C. Our experimental validation using co-immunoprecipitation and proximity ligation assays confirmed that KIF1C interacts with YWHAG, consistent with a previous report by Dorner et al.¹¹. In the context of Hippo signalling, 14-3-3 proteins bind phosphorylated YAP and sequester it in the cytoplasm, thereby inhibiting YAP-dependent transcriptional activation^33,34,35^. Importantly, KIF1C overexpression increased the nuclear localisation of YAP, confirmed by immunostaining. Immunoblot analysis further revealed decreased levels of phosphorylated YAP and increased total YAP expression, suggesting enhanced YAP activation.

Mechanistically, our study suggests that KIF1C may regulate cardiomyocyte proliferation through modulation of the Hippo–YAP signalling pathway, a central regulator of cardiac regeneration. The Hippo pathway functions as a critical inhibitor of organ growth by promoting phosphorylation and cytoplasmic retention of the transcriptional co-activator YAP, thereby preventing activation of pro-proliferative gene programmes^36,37^. Conversely, inhibition of Hippo signalling allows YAP to translocate into the nucleus and activate transcriptional programmes that promote cardiomyocyte proliferation and cardiac regeneration^38,39^. Consistent with these studies, activation of YAP signalling has been shown to enhance cardiomyocyte proliferation and improve cardiac repair following injury.

While our findings establish a novel role for KIF1C in regulating cardiomyocyte proliferation and cardiac regeneration, several questions remain to be addressed. The precise molecular mechanism by which KIF1C modulates YWHAG-YAP interactions remains unclear, and further studies will be needed to determine whether KIF1C-mediated signalling can be harnessed therapeutically in adult hearts following cardiac injury.

## Conclusion

In conclusion, our study identifies KIF1C as a novel regulator of cardiomyocyte proliferation and cardiac regeneration. Using neonatal hypertrophic models, we demonstrated that reduced KIF1C expression results in decreased regenerative capacity and progression to pathological hypertrophy. Functional studies reveal that restoring KIF1C enhances cardiomyocyte proliferation, mitigates hypertrophic remodelling, and preserves cardiac function during pathological stress. Mechanistically, KIF1C interacts with the scaffold protein YWHAG (14-3-3γ) and modulates Hippo–YAP signalling, thereby promoting YAP activation and cardiomyocyte proliferation. These findings uncover a previously unknown link between cytoskeletal motor proteins and regenerative signalling pathways in the heart. Altogether, our findings indicate that targeting the KIF1C-YWHAG–YAP axis may serve as a promising strategy for enhancing cardiomyocyte regeneration and improving cardiac repair following pathological stress or myocardial injury.

## Author Contribution Statement

BY designed the research studies, performed experiments, and analysed data. SP, VB, AG, HS and AG performed experiments and acquired data. BY and KJ wrote the manuscript. KJ conceptualised, supervised the study, and obtained funding.

## Acknowledgement

We thank Dr Chandra Prakash Pandey, Dr Sheeba Saji Samuel, Mr Anil Kumar Verma, and Dr Yog Raj for technical help in microscopy, Mr Pankaj Shukla and SATHI, BHU, for echocardiography, and the Sophisticated Analytical Instrument Facility and Research Division, CSIR - Central Drug Research Institute. CSIR THUNDER (BSC0102) and MOES (GAP0118) Intravital Facility and Laboratory Animal Facility of CSIR - Central Drug Research Institute are acknowledged.

## Nonstandard Abbreviations and Acronyms

AAV: adeno-associated virus
Ang II: angiotensin II
ANP: atrial natriuretic peptide β-MHC beta myosin heavy chain
CMs: cardiomyocytes
CMV: Cytomegalovirus
GFP: Green fluorescent protein
ISO: isoproterenol
KIF1C: kinesin family member 1C
NMCMs: neonatal mouse cardiomyocytes
NR: non-regenerative
PCNA: proliferating cell nuclear antigen
pHH3: phospho-histone H3
R: regenerative
WGA: wheat germ agglutinin
YAP: yes associated protein

